# Phenotype-linked physiological drift during brain scanning reorganizes the connectome and distorts brain-wide association studies

**DOI:** 10.64898/2026.11.30.770240

**Authors:** Cole Korponay, Tianye Zhai, Lisa Nickerson, Blaise Frederick, Amy Janes

## Abstract

**INTRODUCTION:** Brain-wide association studies (BWAS) are commonly interpreted as revealing links between phenotypes and intrinsic brain organization. However, changes in arousal amidst the low-stimulation fMRI scanning environment modulate brain organization and confound its measurement via physiological effects on the fMRI signal. Moreover, arousal trajectories during brain scanning may differ systematically across subjects with distinct phenotypic profiles. Collectively, these phenomena may yield apparent differences in intrinsic brain architecture in BWAS that are largely attributable to phenotype-linked differences in physiological arousal dynamics during brain scanning.

**RATIONALE:** We tested this hypothesis across 284 diverse phenotypes in a sample of 933 young adults and conducted a focused test case on socioeconomic status (SES). Recent fMRI BWAS findings unexpectedly localized the predominant neural imprint of SES to primary sensorimotor systems prominent in arousal-related brain maps, suggesting that SES principally shapes cortical organization via disparities in sleep and stress. However, primary sensorimotor systems are disproportionately sensitive to the neural and physiological changes that accompany arousal fluctuations during fMRI scanning itself. Given SES-related disparities in phenotypes that may impact vigilance during scanning sessions, we tested whether the SES BWAS map largely reflects SES-linked differences in arousal dynamics during scanning. To do so, we tracked within-scan arousal trajectories and addressed their physiological effects on the fMRI signal using Regressor Interpolation at Progressive Time Delays (RIPTiDe), validating findings with peripheral physiological recordings. Across all 284 phenotypes, we tested the sensitivity of BWAS effect size magnitudes, temporal stabilities, and spatial patterning to within-scan arousal dynamics.

**RESULTS:** Lower SES (indexed by educational attainment) was significantly associated with more “physiological drift” during fMRI scanning (r = −0.08, p = 0.018) but not with baseline arousal physiology, implicating differential responses to the scanning environment in producing arousal-related SES brain patterns. SES-linked cognitive, physical and health behavior differences mediated 70% of this effect. Physiological drift was accompanied by functional connectome reweighting across scanning (r = 0.82, p < 0.001), with which SES displayed the strongest correlation across all 284 phenotypes. Concordantly, SES *r*_BWAS_ increased by 69.3% between the beginning and end of scanning sessions, with disproportionate amplification in sensorimotor cortex (147.7%). Accounting for physiological drift with RIPTiDe reduced apparent sensorimotor enrichment (1.49-fold) to chance levels (0.97-fold) and clarified a stable SES BWAS pattern with strongest effects in cognitive and association networks. Phenotypes spanning personality, demographics, cognition and substance use also displayed significant correlations with physiological drift. The *r*_BWAS_ of 57 phenotypes changed by at least 25% across scanning, with consistently disproportionate reweighting in sensorimotor regions. Combining voxel-level physiological denoising with subject-level arousal adjustment achieved the best balance of temporal and spatial BWAS stability. Measures of physiological state (e.g., breathing rate variability) displayed stronger *r*_BWAS_ effect sizes than all other phenotypes, including sex, by a substantial margin.

**CONCLUSION:** Physiological arousal state is the dominant axis of brain organization, and phenotype-linked physiological drift during brain scanning materially reshapes the apparent strength and spatial distribution of BWAS effects across diverse phenotypes. Findings clarify outsized SES-related sensorimotor fMRI effects as a physiological artifact of predominantly cognition-driven differences in arousal drift during scanning, and reconceptualize sensorimotor fMRI signal as a read-out of current arousal rather than a trait-like arousal index. Accounting for phenotype-linked physiological drift is critical for distinguishing intrinsic neural differences in BWAS.

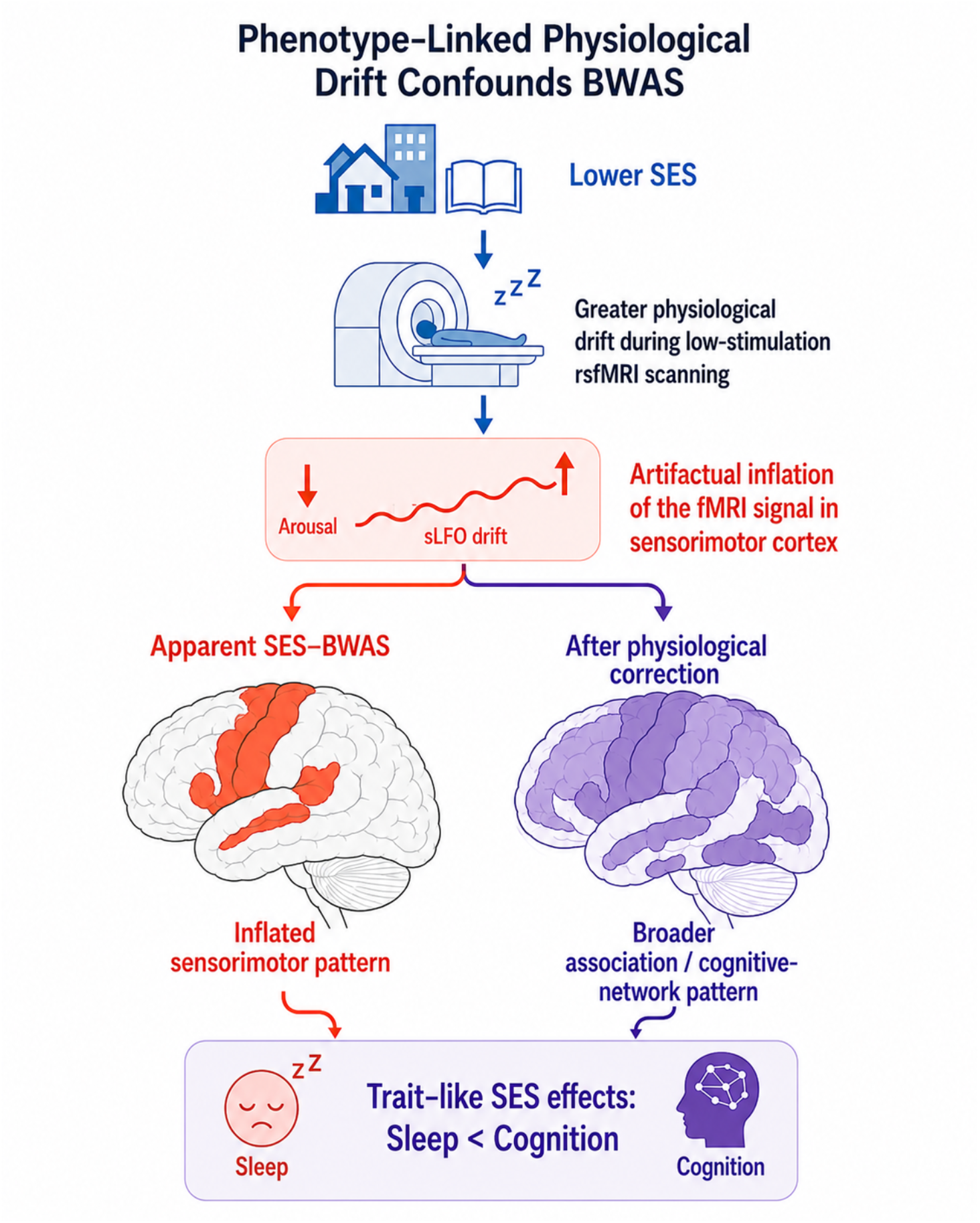

**Abstract:** Arousal-related neural and physiological changes have substantial, spatially heterogeneous effects on the fMRI signal. Moreover, individuals differ systematically in arousal dynamics during the low-stimulation resting-state fMRI environment. Leveraging within-scanner measurement of arousal-related hemodynamics and physiology in a large sample of healthy young adults (n = 933), we show that phenotype-linked differences in arousal trajectories during fMRI scanning become conflated with differences in intrinsic brain architecture in brain-wide association studies (BWAS). Diverse phenotypes spanning personality, demographics, cognition and substance use displayed significant links to arousal-related “physiological drift” during scanning, contributing to substantial BWAS effect size inflation or suppression and spatial redistribution of measured effects. Notably, correcting for phenotype-linked physiological drift recast socioeconomic status (SES) brain-wide associations, indexed by educational attainment, from a sensorimotor-enriched pattern seemingly reflecting sleep and stress disparities to an association network weighted pattern most strongly reflecting cognition differences. Collectively, findings highlight physiological state as the dominant axis of functional connectome organization during brain scanning and underscore the critical need to account for phenotype-linked physiological drift in BWAS.

## Main Text

Participants undergoing resting-state functional magnetic resonance imaging (rsfMRI) lie still for prolonged periods inside a sparse magnetic bore, subject to little stimulation beyond monotonous, ear-plug-dampened noises and vibrations from the scanner. Such conditions promote a dwindling of physiological arousal^1,2^. Seminal work by Tagliazucchi and Laufs^3^ found electrophysiological evidence of sleep in approximately one-third of participants undergoing rsfMRI within four minutes of scan start, and in approximately half of participants by ten minutes. These changes in arousal coincide with marked changes in the brain’s functional connectome^4–7^, including in global signal amplitude^8^, large-scale network integration^9^ and dynamics^10,11^, and functional connectivity (FC) strengths^12^. Yet, most fMRI studies do not explicitly measure or model between-subject differences or within-subject changes in arousal during scanning, instead treating the measured brain connectomes as person-specific, trait-like measures of individual brain organization.

Were arousal dynamics uniform or randomly distributed across subjects and the brain, this would be of little practical significance. But a recent review^13^ of vigilance effects in resting state fMRI emphasizes that arousal during scanning can vary systematically across subjects due to factors like medication use, disease state, or anxiety, concluding that unmodeled differences in wakefulness can confound between-subject or group differences in effects of interest. And simultaneous electrophysiology-fMRI studies have demonstrated that arousal-related changes in fMRI-inferred neural activity are spatially structured across the brain^7,14,15^. Consequently, arousal variability between and within subjects during fMRI scanning may also confound the apparent anatomical distribution of effects of interest.

Changes in arousal are also accompanied by changes in respiration, cardiac activity, vascular tone, and other systemic physiological processes that themselves influence the fMRI blood oxygen level-dependent (BOLD) signal used to infer neural connectivity. Recent work characterizes a major pathway for these effects: systemic low-frequency oscillations (sLFOs), hemodynamic fluctuations arising from arousal-related physiological processes that propagate through the vasculature. Because sLFOs occupy the same frequency range used to estimate neural FC and are spatiotemporally nonstationary, they are not explicitly modeled or removed by field-standard fMRI denoising procedures^12^. Consequently, arousal-related physiological changes can meaningfully influence BOLD FC estimates. These sLFO-mediated physiological effects on the BOLD signal also manifest unevenly across the brain, with disproportionate influence in primary motor and sensory cortices that can drive spatially heterogenous distortion of neural FC estimates^12^.

Collectively, arousal during rsfMRI scanning can vary systematically across individuals, its neural instantiation is spatially structured, and its accompanying physiological changes alter the BOLD signal in a spatially heterogeneous manner that bypasses conventional fMRI denoising. These dynamics present a fundamental challenge for identifying features of intrinsic functional brain organization that vary with phenotypes of interest, a main goal of fMRI brain-wide association studies (BWAS). Namely, if a phenotype of interest systematically interacts with arousal responses to the fMRI scanning environment, BWAS effects may conflate phenotypic differences in neural and physiological arousal dynamics during scanning with phenotypic differences in intrinsic brain organization.

These concerns come to a head in a recent large-scale fMRI study examining BWAS across hundreds of phenotypes in multiple datasets^16,17^. Socioeconomic status (SES)-related variables exhibited the strongest and most reproducible associations with resting-state FC, implicating socioeconomic circumstances as a predominant sculptor of intrinsic brain organization. Strikingly, however, SES and related intelligence quotient (IQ) effects were concentrated in primary motor and sensory systems. The prominence of these systems in brain maps previously associated with sleep, stimulant exposure, and norepinephrine receptor density was interpreted as evidence that SES may predominantly shape brain organization via disparities in sleep and stress that leave a lasting imprint on arousal-related brain circuitry^16,17^. However, arousal-related sensorimotor fMRI signals may be alternatively understood as physiologically modulated readouts of real-time arousal state, rather than as neural signatures of habitual arousal or its regulatory circuitry. Through this lens, the observed SES BWAS pattern could largely reflect SES-linked differences in responsiveness to the scanning environment. Such differences need not arise from disparities in sleep or stress; cognitive and attentional capacity, physical health, and other individual characteristics known to differ across SES may also influence the ability to sustain vigilance and engagement under prolonged, low-stimulation conditions. This concern extends beyond SES to any phenotype associated with differential neural or physiological responses to the scanning environment.

Here, we tested these implications in an independent sample of 933 young adults from the Human Connectome Project-Young Adult (HCP-YA) cohort, leveraging HCP-YA’s repeated scanning design and within-scanner modeling of arousal-related, physiology-driven hemodynamics (i.e., sLFOs) with Regressor Interpolation at Progressive Time Delays (RIPTiDe). We first asked whether arousal-related physiological drift, measured as changes in the sLFO, during fMRI scanning varied with SES (indexed by educational attainment), and how this drift impacted functional connectome weights across scanning. We then tested the sensitivity of SES BWAS magnitude, temporal stability, and spatial distribution to arousal-related physiological contamination via RIPTiDe-based sLFO denoising. Finally, we extended this framework across 283 other diverse phenotypes to determine how broadly phenotype-linked physiological drift impacts BWAS.

## Results

### Physiological drift varies with SES

SES, indexed by educational attainment in HCP-YA, was unrelated to baseline physiological arousal (**Fig. 1a**), indexed by brain-wide mean sLFO strength at the start of HCP-YA scanning sessions (during the first quarter of each day’s initial resting-state fMRI run; ∼3.5 min), r =.02, p = 0.626). Nor was SES associated with mean physiological arousal (**Fig. 1b**) across HCP-YA’s four resting-state fMRI runs (r = −.02, p =.605). Instead, SES was selectively associated with the trajectory of physiological arousal across scanning (**Fig. 1c**). Lower SES was associated with a greater increase in sLFO (i.e. a greater reduction in arousal) between the beginning and end of scanning sessions (r = −.08, p =.018). These findings indicate that participants with different levels of SES began scanning in comparable physiological states but followed systematically different physiological trajectories as scanning progressed.

**Figure 1.**
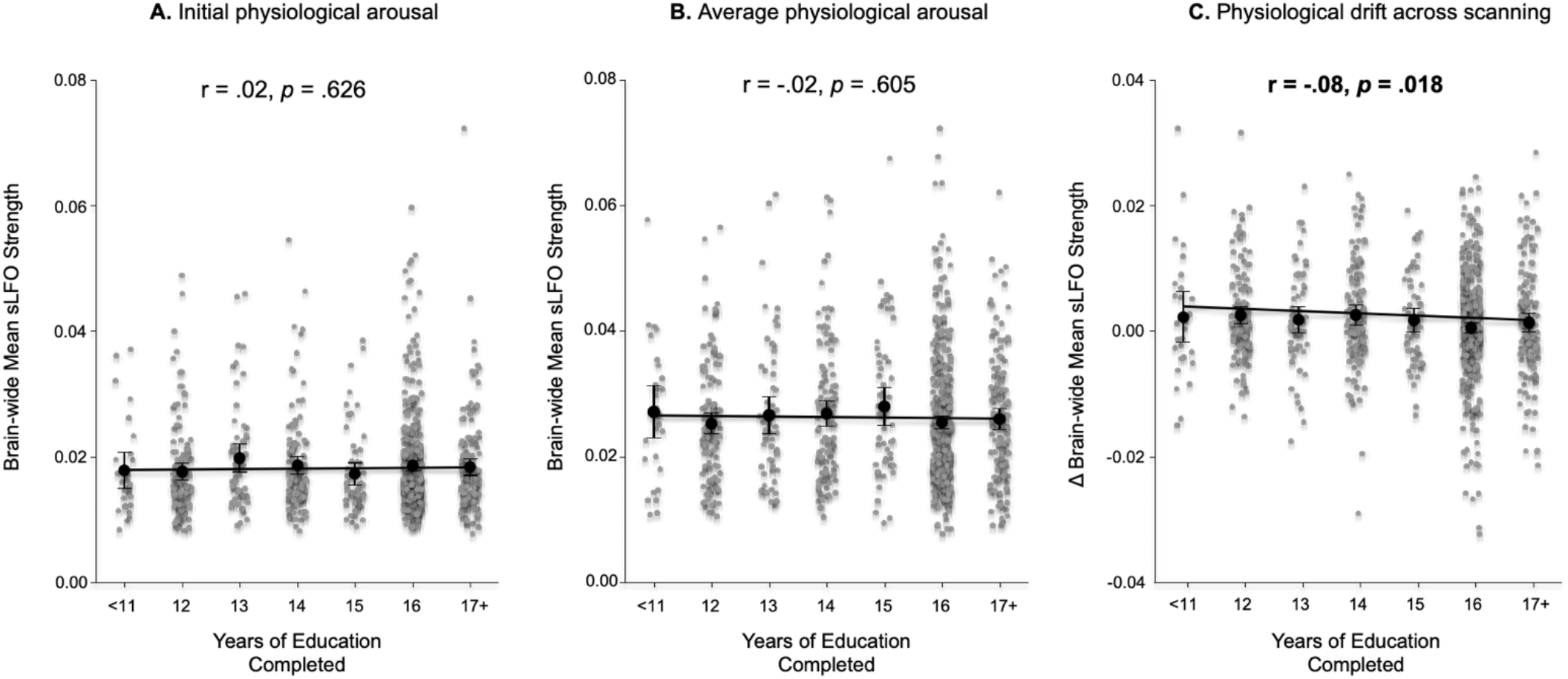
SES is associated with physiological drift across scanning, not initial or average physiological arousal. **(a)** Brain-wide mean sLFO strength at the start of scanning, calculated from the first quarter of each day’s initial resting-state run and averaged across days, as a function of SES, indexed by educational attainment. **(b)** Brain-wide mean sLFO strength averaged across all four resting-state runs. **(c)** Physiological drift (ΔsLFO), defined as mean brain-wide sLFO strength in second-position minus first-position runs. Gray points represent individual participants and black points show means within education levels. SES was unrelated to initial or average sLFO strength but was negatively associated with ΔsLFO (*r* = −.08, *p* =.018), indicating greater physiological drift among participants with lower educational attainment.

### Cognition and health – not sleep or stress – mediate SES-linked physiological drift

We next examined which SES-linked characteristics might be responsible for mediating differential physiological responses to the scanning environment across the SES spectrum. Variables were screened for significant associations with both SES and physiological drift, identifying six as potential mediators: crystallized cognition, reading ability, vocabulary ability, physical endurance, current smoking status and employment status. To construct a parsimonious parallel mediation model, we included the strongest representative measure for each conceptual domain: crystallized cognition for cognitive capacity, endurance for physical functioning, and current smoking for health behavior. Employment was excluded because of its conceptual proximity to SES itself, rather than being a clearly distinct downstream explanatory pathway. Lower SES was associated with lower crystallized cognition (r =.504, p < 0.001), lower physical endurance (r =.302, p < 0.001), and greater likelihood of current smoking (r = −.284, p < 0.001). Meanwhile, greater physiological drift was associated with lower crystallized cognition (r = −.096, p =.0033), lower endurance (r = −.079, p =.0158), and greater likelihood of smoking (r =.071, p =.031). Notably, while both global sleep quality (r = −.149, p < 0.001) and perceived stress (r = -.08, p = 0.019) were associated with SES, neither was associated with physiological drift (sleep quality: r = −.033, p =.320; stress: r =.01, p =.681), and thus did not meet criteria for inclusion in the mediation model.

The age- and sex-adjusted parallel mediation analysis confirmed a significant total effect of SES on physiological drift (c = −.077, p =.020), a significant combined indirect effect through the three mediators (ab = −.054, family-cluster bootstrap 95% CI [−.097, −.013], p =.010), and a non-significant residual direct effect after inclusion of the mediators (c′ = −.023, p =.566), meeting conventional criteria for full statistical mediation (**Fig. 2**). The combined indirect pathway accounted for approximately 70% of the SES-physiological drift association. Overall, findings indicate that SES-linked differences in cognition, physical endurance, and smoking behavior – not sleep or stress – predominantly account for differences in physiological responses to the low-stimulation scanning environment across levels of SES.

**Figure 2.**
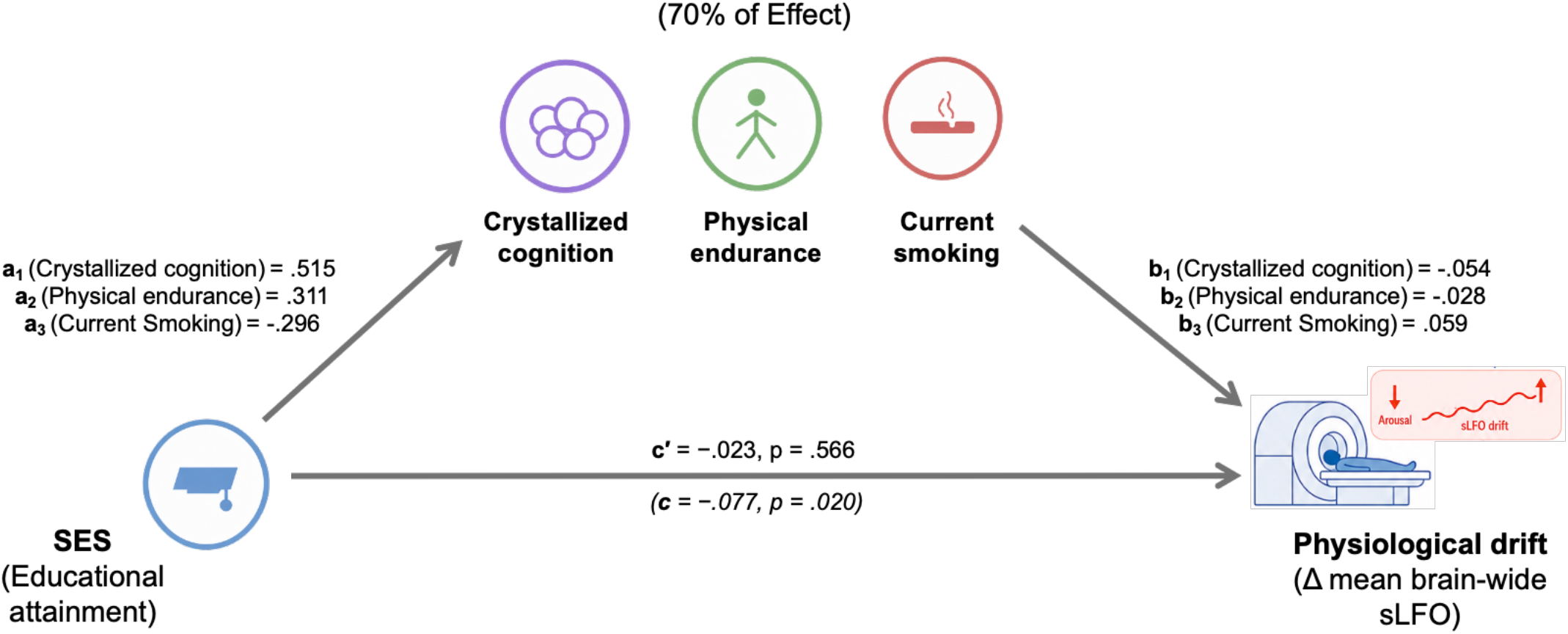
***Cognitive, physical, and health behavior differences mediate the association between SES and physiological drift.*** Parallel mediation model testing crystallized cognition, physical endurance, and current smoking as simultaneous mediators of the association between educational attainment and ΔsLFO (n = 925), adjusting for age and sex. Standardized path coefficients are shown. The total effect of education on ΔsLFO was significant (c = −.077, p =.020), whereas the residual direct effect after inclusion of the mediators was not (c′ = −.023, p =.566). The combined indirect effect was −.054 (family-cluster bootstrap 95% CI [−.097, −.013], p =.010), accounting for approximately 70% of the education–physiological drift association.

### SES-linked physiological drift reweights the connectome and BWAS map

Next, we examined the effect of SES-related physiological drift on reweighting of the functional connectome and BWAS effects across scanning. Within subjects, mean FC increased by 14.6% from the first to second portions of scanning sessions (t(931)=12.48, p < 0.001), with disproportionately larger increases for sensorimotor-involving edges (17.1%) than for non-sensorimotor edges (13.6%; **Fig. 3a**). Subjects’ average magnitude of connectome reweighting across scanning was significantly associated with their SES (r = −.117, p <.001) (**Fig. 3b**), and SES ranked first among all 284 examined phenotypes in its association with the spatial pattern of connectome reweighting, as indexed by mean absolute SES–Δ*FC* correlation across all 55,278 connectome edges (**Table S1**). This effect was partly mediated by SES’s relationship with physiological drift, which was tightly coupled to the magnitude of connectome reweighting between the beginning and end of scanning sessions (r =.82, p < 0.001) (**Fig. 3c**). This effect size was cut in half, but still of moderate strength, after RIPTiDe denoising (r =.42, p < 0.001) (**Fig. 3c-d)** implicating non-physiological changes (e.g., neural arousal-related changes) in some component of connectome reweighting.

**Figure 3.**
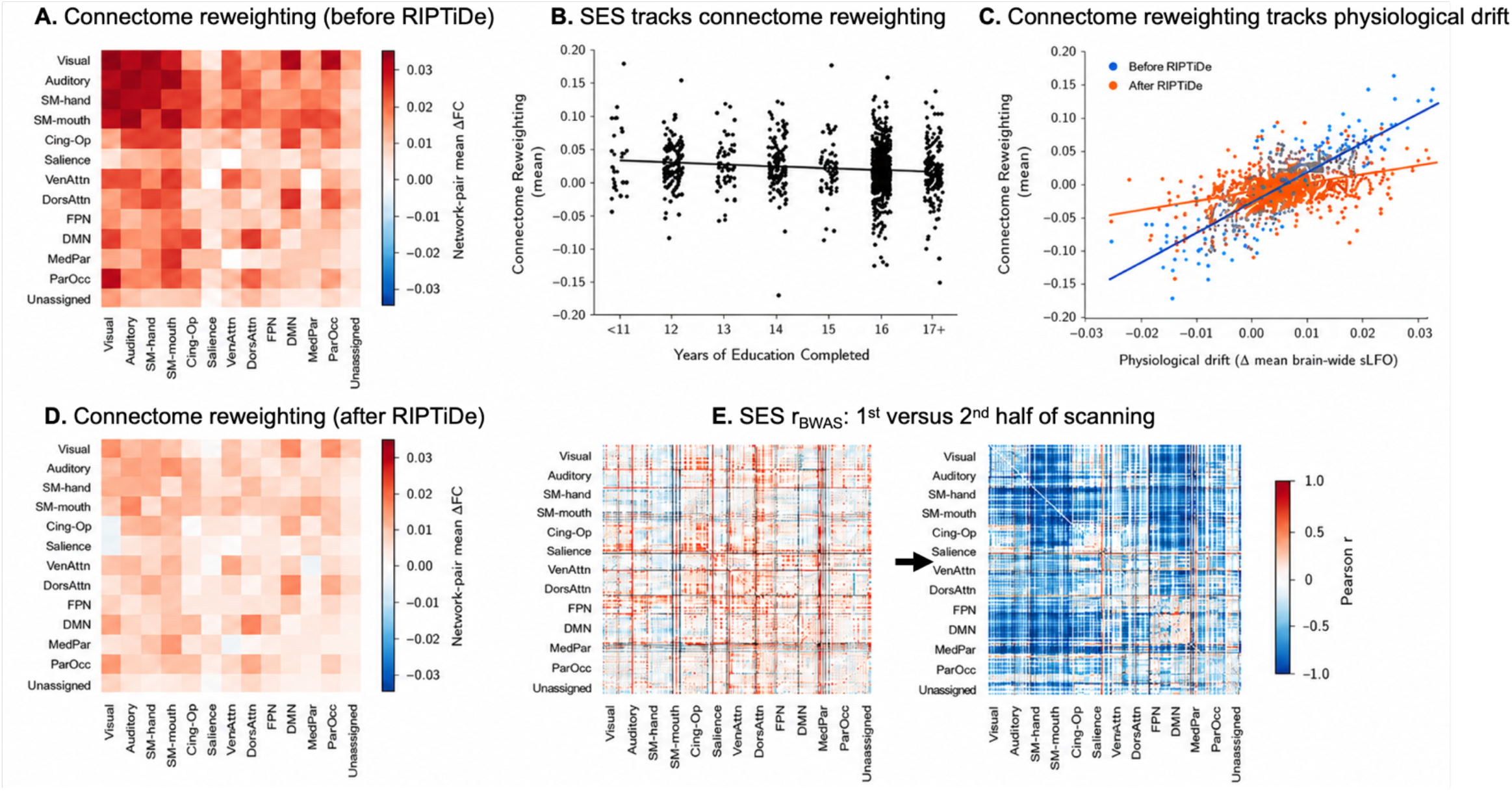
SES-linked physiological drift reweights the connectome and SES BWAS map across scanning. **(a)** Mean FC change (ΔFC) between the first and second acquisitions of scanning sessions, summarized by Gordon network pair, before RIPTiDe denoising. **(b)** Relationship between educational attainment/SES and mean within-participant connectome reweighting. **(c)** Relationship between physiological drift (ΔsLFO) and connectome reweighting before and after RIPTiDe denoising. Physiological drift was strongly coupled to connectome reweighting before RIPTiDe (*r* =.82, *p* <.001), with the association attenuated after RIPTiDe (*r* =.42, *p* <.001). **(d)** Network-pair ΔFC between the first and second acquisitions of scanning sessions, after RIPTiDe denoising. **(e)** Signed edgewise SES–FC correlations for first- and second-scan connectomes. SES *r*BWAS, defined as mean absolute SES–FC correlation across all 55,278 cortical edges, increased by 69.3% from first- to second-position runs.

Findings motivated direct testing of how SES BWAS effect size magnitude and spatial organization changed across scanning. Mean SES |*r|*_BWAS_ increased by 69.3% between the first and second runs of fMRI scanning sessions – the third-largest percentage change among the 284 examined phenotypes (**Table 1**). Underlying this inflation in absolute BWAS effect size was a progressive intensification of negative correlation between SES and FC across scanning (**Fig. 3e**). This change was disproportionately concentrated in sensorimotor connections: mean SES |*r|*_BWAS_ for sensorimotor-involving edges increased by 147.7% across scanning sessions, compared with 46.0% for non-sensorimotor edges (**Fig. 3e**).

**Table 1.**
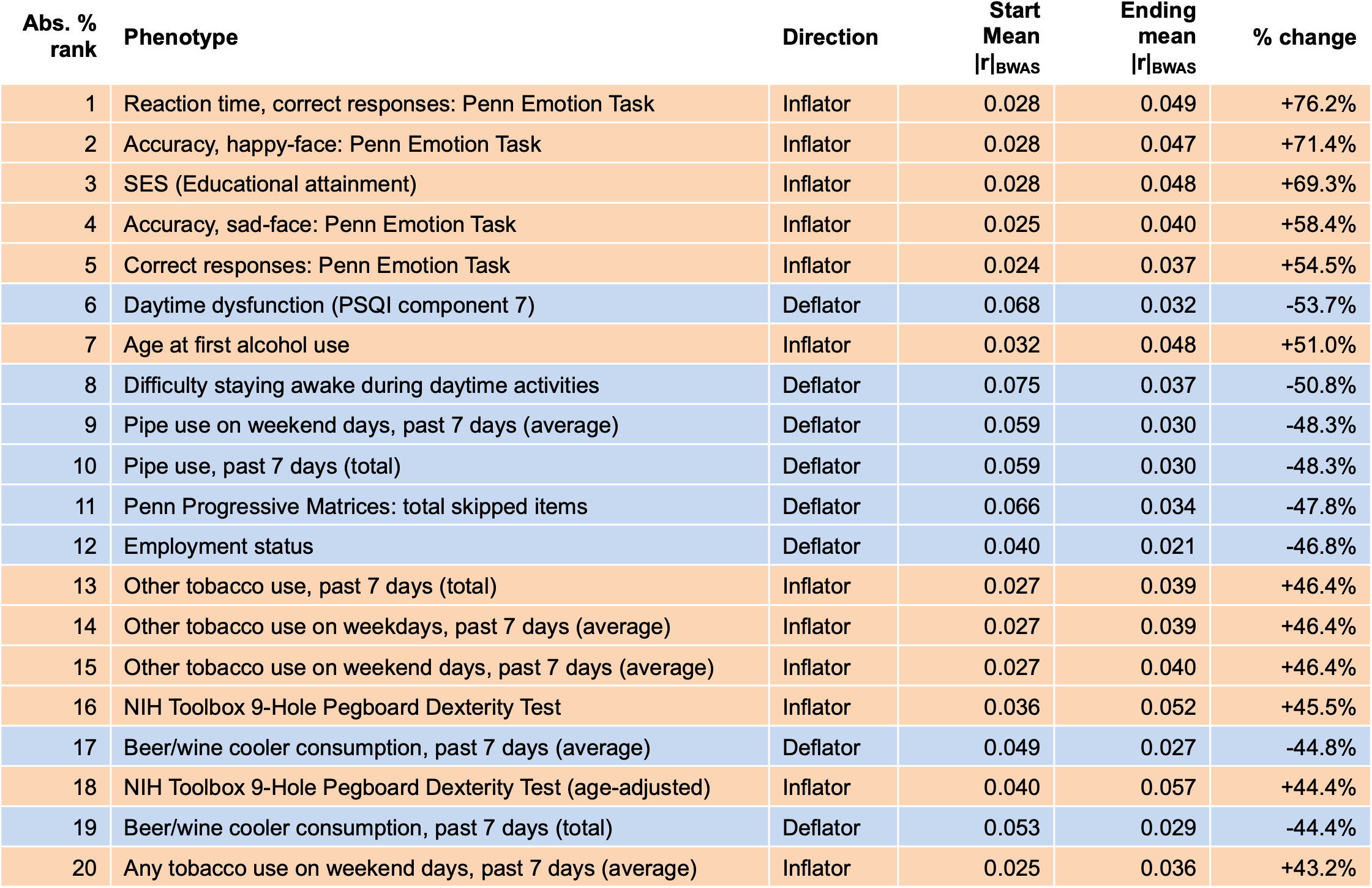
Phenotypes exhibiting the largest change in brain-wide association strength across scanning sessions. The 20 phenotypes with the largest absolute percentage change in *r*_BWAS_ between first and second runs within scanning sessions under conventional processing are shown, ranked by absolute percentage change. *r*_BWAS_ is the mean absolute phenotype–FC correlation across all 55,278 cortical edges. “Inflator” denotes an increase and “deflator” a decrease in *r*_BWAS_ between the first to second runs of a scanning sessions. SES showed the third-largest absolute change (+69.3%). Values displayed correspond to the starting and ending mean |*r*|_BWAS_ and the percentage change between them.

| **Abs. % rank** | **Phenotype** | **Direction** | **Start Mean \|r\|<sub>BWAS</sub>** | **Ending mean \|r\|<sub>BWAS</sub>** | **% change** |
|---|---|---|---|---|---|
| 1 | Reaction time, correct responses: Penn Emotion Task | Inflator | 0.028 | 0.049 | +76.2% |
| 2 | Accuracy, happy-face: Penn Emotion Task | Inflator | 0.028 | 0.047 | +71.4% |
| 3 | SES (Educational attainment) | Inflator | 0.028 | 0.048 | +69.3% |
| 4 | Accuracy, sad-face: Penn Emotion Task | Inflator | 0.025 | 0.040 | +58.4% |
| 5 | Correct responses: Penn Emotion Task | Inflator | 0.024 | 0.037 | +54.5% |
| 6 | Daytime dysfunction (PSQI component 7) | Deflator | 0.068 | 0.032 | -53.7% |
| 7 | Age at first alcohol use | Inflator | 0.032 | 0.048 | +51.0% |
| 8 | Difficulty staying awake during daytime activities | Deflator | 0.075 | 0.037 | -50.8% |
| 9 | Pipe use on weekend days, past 7 days (average) | Deflator | 0.059 | 0.030 | -48.3% |
| 10 | Pipe use, past 7 days (total) | Deflator | 0.059 | 0.030 | -48.3% |
| 11 | Penn Progressive Matrices: total skipped items | Deflator | 0.066 | 0.034 | -47.8% |
| 12 | Employment status | Deflator | 0.040 | 0.021 | -46.8% |
| 13 | Other tobacco use, past 7 days (total) | Inflator | 0.027 | 0.039 | +46.4% |
| 14 | Other tobacco use on weekdays, past 7 days (average) | Inflator | 0.027 | 0.039 | +46.4% |
| 15 | Other tobacco use on weekend days, past 7 days (average) | Inflator | 0.027 | 0.040 | +46.4% |
| 16 | NIH Toolbox 9-Hole Pegboard Dexterity Test | Inflator | 0.036 | 0.052 | +45.5% |
| 17 | Beer/wine cooler consumption, past 7 days (average) | Deflator | 0.049 | 0.027 | -44.8% |
| 18 | NIH Toolbox 9-Hole Pegboard Dexterity Test (age-adjusted) | Inflator | 0.040 | 0.057 | +44.4% |
| 19 | Beer/wine cooler consumption, past 7 days (total) | Deflator | 0.053 | 0.029 | -44.4% |
| 20 | Any tobacco use on weekend days, past 7 days (average) | Inflator | 0.025 | 0.036 | +43.2% |

### Accounting for physiological drift clarifies a trait-like SES-BWAS map

Removing the contribution of physiological drift to the BOLD signal with RIPTiDe denoising clarified a redistributed pattern of trait-like SES BWAS effects across brain systems (**Fig. 4a-d**). Mean SES |*r|*_BWAS_ within sensorimotor-involving edges decreased by 9.7%, whereas mean SES |*r|*_BWAS_ outside sensorimotor systems increased by 8.2%. Among the strongest 5% of SES-associated edges, sensorimotor enrichment declined from 1.49-fold to .97-fold, corresponding to chance-level representation; among the strongest 1%, enrichment declined from 1.17-fold to .68-fold.

**Figure 4.**
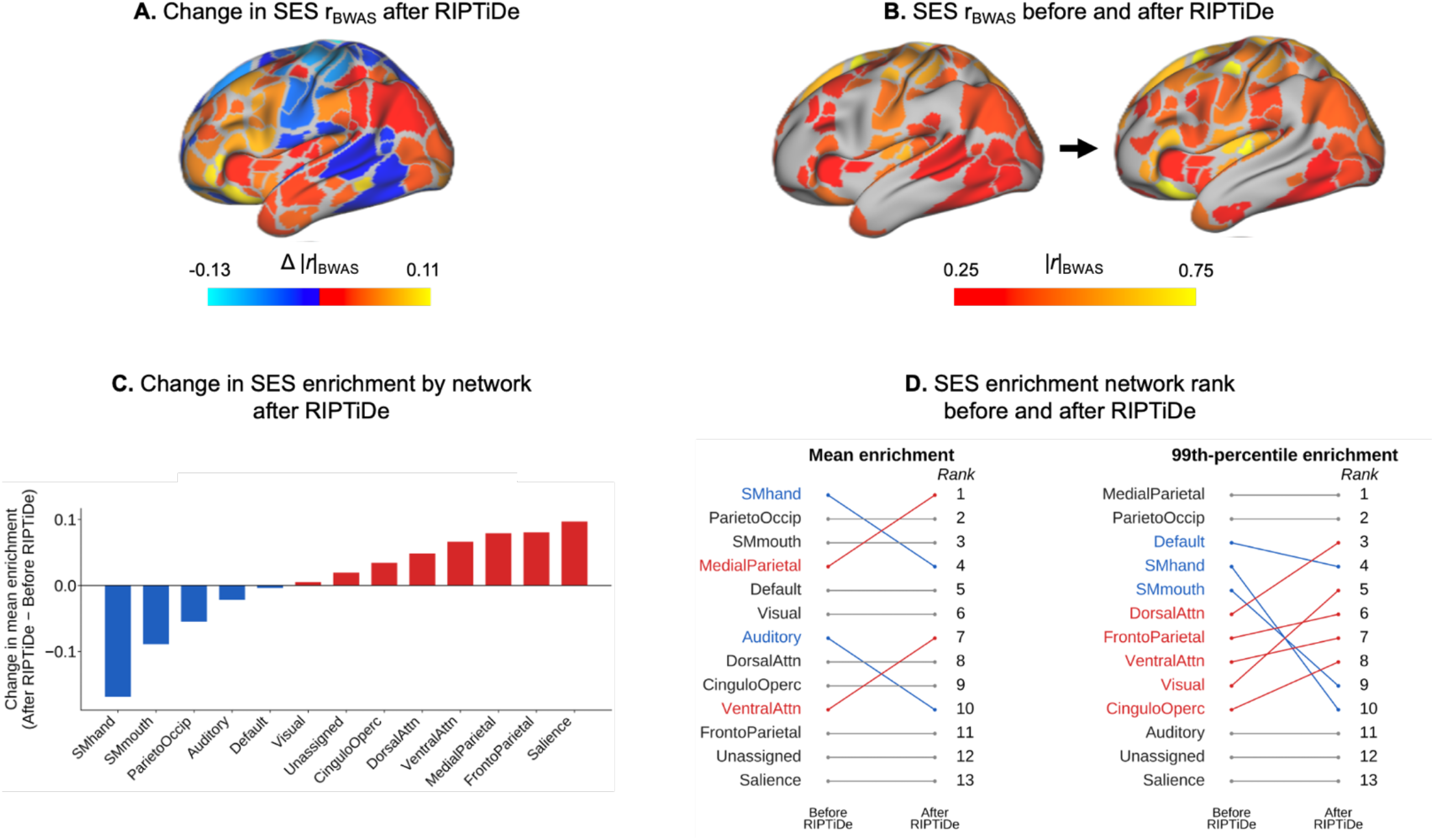
RIPTiDe denoising redistributes the spatial topology of SES brain-wide associations. **(a)** Change in parcelwise SES association strength after RIPTiDe relative to conventional processing; cooler values indicate reduced and warmer values increased SES association strength. **(b)** Parcelwise SES association strength before and after RIPTiDe denoising. **(c)** RIPTiDe-induced change in mean SES enrichment across Gordon networks. **(d)** Network rankings before and after RIPTiDe according to mean and 99th-percentile parcelwise SES enrichment. RIPTiDe preferentially reduced sensorimotor prominence while increasing the relative representation of medial-parietal, parieto-occipital, default mode, frontoparietal, and attention systems.

Meanwhile, representation of broad association-network edges among the strongest 5% increased correspondingly, from 1.11-fold enrichment in conventionally processed maps to 1.29-fold after RIPTiDe denoising. The strongest denoised associations were particularly prominent in medial-parietal, parieto-occipital, default-mode, frontoparietal, and attention systems. Physiological denoising therefore reduced inflated sensorimotor SES |*r|*_BWAS_ concentration while increasing the relative prominence of a broader SES-associated pattern involving higher-order association systems (**Fig. 4a-d**). Together, these findings distinguish state-dependent sensorimotor amplification from a more intrinsic, distributed SES-associated component of functional brain organization.

While attenuating the influence of physiological drift spatially redistributed SES brain-wide associations, it did not weaken the overall SES BWAS effect size. Mean absolute SES–FC correlation, computed across the 55,278 edges of the four-run-average connectome, increased from .03653 in conventionally processed data to .03751 after RIPTiDe denoising (+2.7%). The 99th percentile of absolute edgewise correlations increased from .10280 to .11048 (+7.5%), and the maximum absolute correlation increased from .17568 to .18177 (+3.5%). Thus, RIPTiDe denoising clarified the spatial distribution of trait-like SES associations without reducing their overall magnitude.

### Trait-like SES associations are more strongly linked to cognition than sleep

In the prior report^16^, SES-related differences in sleep quality were implicated as the principal pathway through which socioeconomic conditions become embedded in functional brain organization, particularly within motor and sensory systems. Having found that physiological drift during scanning accounted for much of the sensorimotor enrichment in the conventionally processed SES-BWAS map, we revisited whether sleep-related variation provided the strongest explanation for the trait-like SES associations that remained after physiological correction.

Starting from the RIPTiDe-denoised four-run-average connectome, we recomputed the edgewise SES–FC association after separately residualizing both SES and each FC edge for each candidate phenotype. For each phenotype we then computed the percentage reduction in mean absolute SES–FC correlation across edges relative to the corresponding unadjusted SES map.

We found that cognitive measures produced the largest attenuation of trait-like SES associations in sensorimotor edges: picture vocabulary, total cognition, and crystallized cognition each reduced mean SES-BWAS strength by approximately 34–36%. By comparison, global sleep quality and sleep amount reduced it by 14.6% and 13.0%, respectively. The same relative pattern was observed outside sensorimotor systems, where cognitive measures consistently produced approximately twice as much attenuation as sleep measures.

### Physiological drift modifies BWAS effects across diverse phenotypes

Phenotype-linked physiological drift and its effects on brain-wide associations were not unique to SES. Phenotypes spanning personality, demographics, cognition, health and substance use displayed significant correlations with physiological drift and connectome reweighting, and the mean *r*_BWAS_ of 57 phenotypes changed by at least 25%, 22 by at least 40%, and 9 by at least 50% between the first and second runs of scanning sessions (**Fig. 5a**). Effects were disproportionately greater for sensorimotor edges across phenotypes: among the ten largest BWAS inflators, *r*_BWAS_ change for sensorimotor-involving edges was 38% greater than for non-sensorimotor-involving edges.

**Figure 5.**
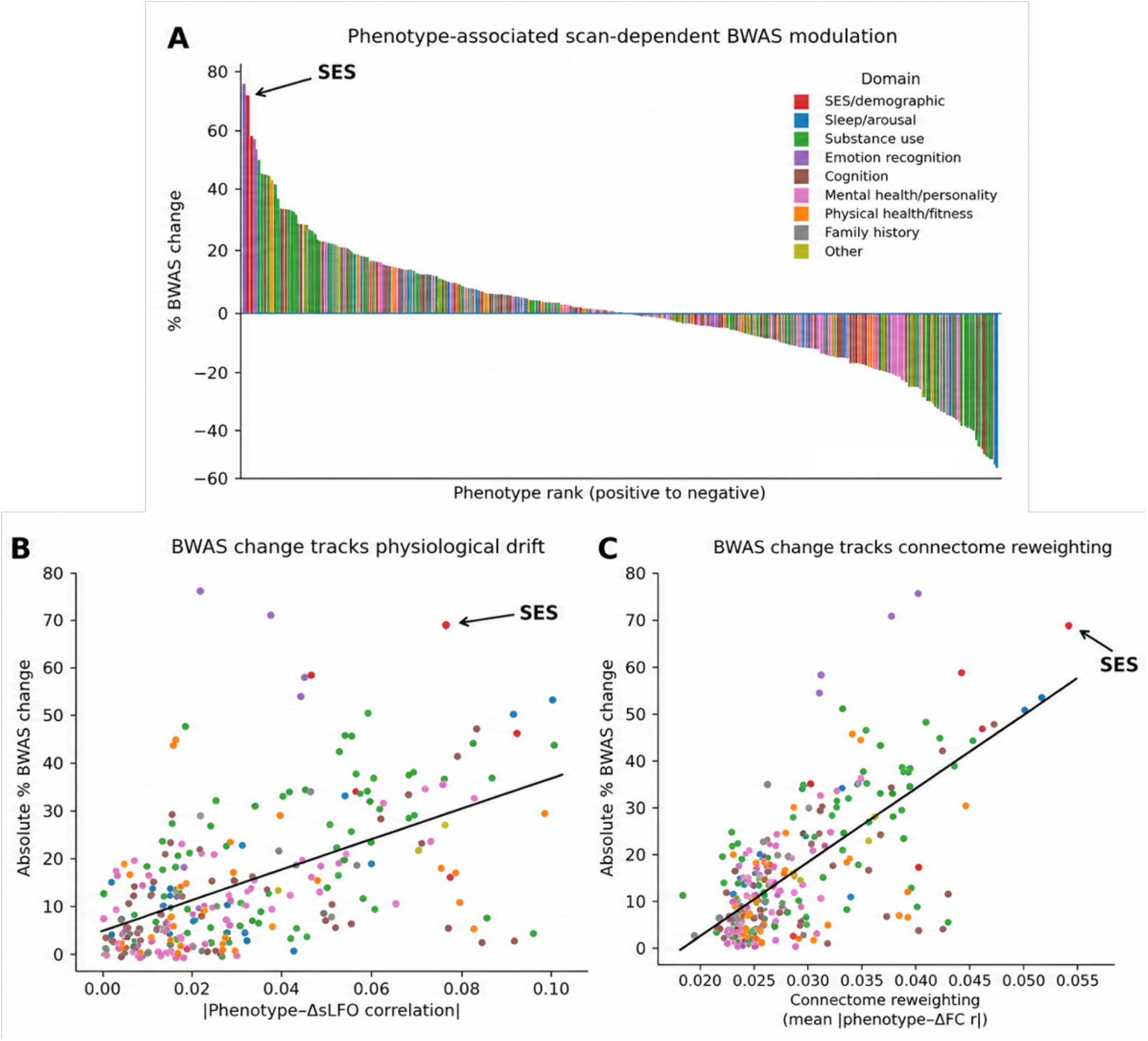
Physiological drift produces widespread, phenotype-specific modulation of brain-wide associations. **(A)** Percentage change in *r*_BWAS_ from first- to second-position runs across the 284 examined phenotypes, ordered from greatest inflation to greatest suppression and colored by phenotype domain. SES (indexed by educational attainment) is indicated. **(B)** Absolute scan-dependent *r*_BWAS_ change as a function of the absolute association between each phenotype and ΔsLFO. **(C)** Absolute *r*_BWAS_ change as a function of the extent to which each phenotype tracked edgewise connectome reweighting, quantified as the mean absolute phenotype–ΔFC correlation across edges. Phenotype *r*_BWAS_ modulation was associated with both physiological drift (*r* =.580, *p* <.001) and connectome reweighting (*r* =.743, *p* <.001).

The magnitude of each phenotype’s *r*_BWAS_ change was tightly coupled to the degree to which it tracked physiological drift (r =.580, p < 0.001; **Fig 5b**) and connectome reweighting (r =.743, p < 0.001; **Fig. 5c**). As such, subject-level variation in physiological drift produced appreciable changes in the phenotype *r*_BWAS_ strength hierarchy across scanning (**Fig. 6**; **Table 2; Table S2)**. The Spearman correlation between phenotype *r*_BWAS_ strength rankings in the first and second runs of scanning sessions was ρ=.769, with a median phenotype rank displacement of 29 positions; only 62% of the 50 strongest phenotypes were retained across run positions.

**Figure 6.**
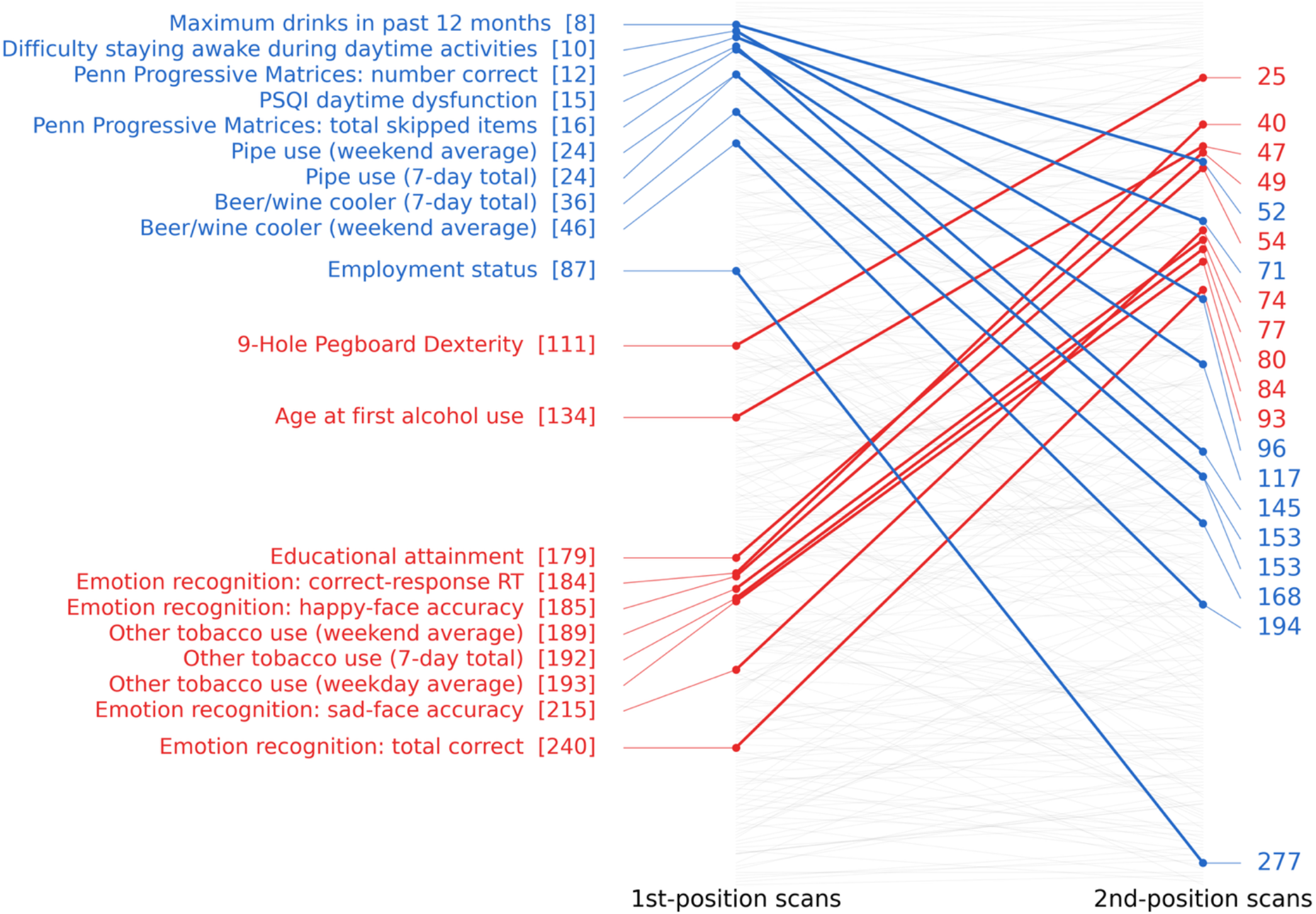
***Physiological drift reorders the phenotype-connectome association hierarchy across scanning.*** Phenotypes were ranked separately in first run and second run scans according to global *r*_BWAS_ strength, defined as the mean absolute phenotype–FC correlation across all 55,278 cortical edges; rank 1 indicates the strongest connectome association. Gray lines show rank changes for all 284 phenotypes. The 10 phenotypes exhibiting the largest percentage increases in *r*_BWAS_ are highlighted in red, and the 10 exhibiting the largest percentage decreases are highlighted in blue. Bracketed values beside phenotype names indicate first-run rank, and numbers at right indicate second-run rank.

**Table 2.** Top phenotype-connectome associations before and after physiological correction (age and sex adjusted). The 20 highest-ranked phenotypes associated with four-run-average FC connectomes after age and sex adjustment, under conventional processing and under combined RIPTiDe + ΔsLFO physiological correction. Rank 1 denotes the strongest mean r_BWAS_. Parenthetical values indicate each phenotype’s conventional-to-corrected rank change. Green indicates promotion to a stronger rank, red indicates demotion, and gray indicates no change.

| **Phenotype ranked by<br>Conventional** | **Rank<br>Conventional<br>→ Corrected** | **Phenotype ranked by<br>RIPTiDe + ΔsLFO** | **Rank<br>Conventional<br>→ Corrected** |
|---|---|---|---|
| Diastolic blood pressure | **1 (→ 1)** | Diastolic blood pressure | **1 (→ 1)** |
| Systolic blood pressure | **2 (→ 9)** | Sleep duration (PSQI C3) | **5 (→ 2)** |
| Delay discounting: \$200 at 1 yr | **3 (→ 3)** | Delay discounting: \$200 at 1 yr | **3 (→ 3)** |
| Hours of sleep/night (PSQI) | **4 (→ 4)** | Hours of sleep/night (PSQI) | **4 (→ 4)** |
| Sleep duration (PSQI C3) | **5 (→ 2)** | Fluid intelligence response time (PMAT) | **15 (→ 5)** |
| Delay discounting AUC (\$200) | **6 (→ 11)** | Processing speed (age-adj.) | **7 (→ 6)** |
| Processing speed (age-adj.) | **7 (→ 6)** | Daytime dysfunction (PSQI C7) | **19 (→ 7)** |
| Processing speed (unadj.) | **8 (→ 8)** | Processing speed (unadj.) | **8 (→ 8)** |
| Delay discounting: \$200 at 3 yrs | **9 (→ 17)** | Systolic blood pressure | **2 (→ 9)** |
| Delay discounting: \$40k at 3 yrs | **10 (→ 13)** | Global sleep quality (PSQI total) | **33 (→ 10)** |
| Delay discounting AUC (\$40k) | **11 (→ 16)** | Delay discounting AUC (\$200) | **6 (→ 11)** |
| Delay discounting: \$40k at 5 yrs | **12 (→ 15)** | Difficulty staying awake (PSQI) | **22 (→ 12)** |
| Delay discounting: \$40k at 10 yrs | **13 (→ 31)** | Delay discounting: \$40k at 3 yrs | **10 (→ 13)** |
| Delay discounting: \$200 at 10 yrs | **14 (→ 33)** | Total cognition composite (age-adj.) | **29 (→ 14)** |
| Fluid intelligence response time (PMAT) | **15 (→ 5)** | Delay discounting: \$40k at 5 yrs | **12 (→ 15)** |
| Vision correction | **16 (→ 34)** | Delay discounting AUC (\$40k) | **11 (→ 16)** |
| Card sorting / flexibility (age-adj.) | **17 (→ 23)** | Delay discounting: \$200 at 3 yrs | **9 (→ 17)** |
| Eye used for color-vision test | **18 (→ 68)** | Anger/aggression | **27 (→ 18)** |
| Daytime dysfunction (PSQI C7) | **19 (→ 7)** | Fluid cognition composite (age-adj.) | **40 (→ 19)** |
| Delay discounting: \$200 at 6 mo. | **20 (→ 22)** | Perceived hostility | **30 (→ 20)** |

Along with SES, phenotypes linked to vigilance (e.g., task reaction times and accuracy, sleep quality) and recent substance use (e.g., tobacco and alcohol use in the past 7 days) displayed the greatest *r*_BWAS_ modulation (**Table 1**). Importantly, some of the changes were increases (i.e., *r*_BWAS_ inflation) and some were decreases (i.e., *r*_BWAS_ compression) (**Fig. 5a**; **Fig 6**). Daytime dysfunction, whose *r*_BWAS_ decreased by more than 50% between the start and end of scanning, illustrates the compression effect. Participants reporting greater daytime dysfunction already began scanning sessions at lower physiological arousal (indexed by higher sLFO; r =.107, p < 0.001), and subsequently showed less physiological drift across scanning (r = -.100, p = 0.002). As a corollary, subjects with less daytime disfunction began scanning in a relatively more alert state but converged toward a lower-arousal state by the end of scanning. This convergence reduced between-participant differentiation in both physiology and connectivity by the end of scanning, suppressing the apparent daytime-dysfunction *r*_BWAS_.

### Complementary benefits of voxel-level and subject-level physiological correction

The greatest stabilization of phenotype *r*BWAS effect sizes was produced by edgewise statistical adjustment for scalar, subject-level physiological drift (i.e., change in brain-wide mean sLFO between first- and second-position scans) (**Table 3**). This improved the phenotype *r*_BWAS_ strength rank stability from ρ=.769 to ρ=.929 and top-50 retention from 62% to 78% (compared to ρ=.838 and 68% after RIPTiDe’s voxel-wise physiological denoising). Similarly, compared to the conventionally denoised data, subject-level physiological drift adjustment yielded the greatest reduction in SES *r*_BWAS_ inflation (from 69.3% to 28.3%; 54.5% for voxel-level RIPTiDe) and in *r*_BWAS_ modulation overall amongst the 57 phenotypes displaying 25% or greater *r*_BWAS_ modulation under conventional denoising (from 40.2% to 15.3%; 25.4% for voxel-level RIPTiDe).

**Table 3.** Complementary effects of voxel-level and subject-level physiological correction on BWAS effect size and topographical stability. BWAS effect size metrics quantifying first-to-second-run stability of phenotype-FC associations: phenotype rank stability is the Spearman correlation between first- and second-run r_BWAS_ rankings across all 284 phenotypes; mean ΔBWAS is the mean absolute percentage change among the 57 phenotypes exhibiting ≥25% absolute r_BWAS_ modulation under conventional processing; SES ΔBWAS is the signed percentage change in SES r_BWAS_. BWAS spatial map metrics quantifying the stability of effect size topography across the brain: sensorimotor enrichment is the representation of sensorimotor-involving edges among the strongest 5% of SES-associated edges relative to their atlas-wide frequency, with 1.0 indicating chance representation; mean ΔFC reduction is the percentage reduction in mean unsigned first-to-second-run edgewise FC change relative to conventional processing. FC spatial redistribution is the percentage reduction in affine-adjusted RMS first-to-second-run connectome change, which removes global offset and scaling to isolate spatial reconfiguration. Bold values indicate the strongest performing primary processing condition for each metric. Last column denotes values for the combined, sequential processing pipeline.

|  |  | **Conventional** | **RIPTiDe<br>(Voxel-level)** | **ΔsLFO<br>(Subject-level)** | **RIPTiDe + ΔsLFO** |
|---|---|---|---|---|---|
| Effect Size Stability | **Phenotype rank stability, ρ** | .769 | .838 | **.929** | .886 |
|  | **Mean 1<sup>st</sup> → 2<sup>nd</sup> scan ΔBWAS** | 40.2% | 25.4% | **15.3%** | 17.0% |
|  | **SES 1<sup>st</sup> → 2<sup>nd</sup> scan ΔBWAS** | +69.3% | +54.5% | **+28.3%** | +35.3% |
| Spatial Map Stability | **SES sensorimotor enrichment, strongest 5% edges** | 1.49× | **0.97×** | 1.54× | 1.05× |
|  | **Reduction in 1<sup>st</sup> → 2<sup>nd</sup> scan mean ΔFC** | -- | **22.8%** | 7.8% | 24.2% |
|  | **Reduction in 1<sup>st</sup> → 2<sup>nd</sup> scan FC spatial redistribution** | -- | **18.7%** | 2.0% | 19.5% |

However, despite strong overlap in the connectome edges impacted by scalar subject-level physiological drift and RIPTiDe’s voxel-level physiological denoising (Pearson *r*=.822; Spearman ρ=.809; both disproportionately implicating sensorimotor edges), subject-level adjustment failed to correct the physiologically-driven spatial distortion of BWAS effects. Sensorimotor enrichment among the strongest 5% of SES-associated edges remained strongly elevated at 1.54-fold after subject-level drift adjustment, whereas voxel-level RIPTiDe reduced it from 1.49-fold in the conventionally denoised data to 0.97-fold. More broadly, voxel-level RIPTiDe reduced mean connectome-wide FC change and overall FC spatial redistribution by 22.8% and 18.7%, respectively, compared to 7.8% and 2.0% for subject-level drift adjustment.

Contributing to this discrepancy is that subject-level drift adjustment produced a 25% smaller mean edgewise correction magnitude and a 66% smaller reduction in temporal connectome reweighting than voxel-level RIPTiDe, which explicitly models the spatially heterogeneous magnitude and timing of systemic sLFO signal at each voxel. Thus, voxel-level RIPTiDe more directly reverses edge-specific physiological FC distortion, whereas subject-level scalar adjustment primarily modifies the between-subject component of those same edges that covaries with physiological drift. The result is that RIPTiDe denoising better addresses the distortion of BWAS spatial maps by physiological drift, while subject-level scalar adjustment better addresses the temporal distortion of overall BWAS effect sizes.

We demonstrate that combining these strategies—RIPTiDe denoising followed by subject-level physiological drift adjustment—provides a well-balanced solution for addressing both spatial and temporal distortions. Relative to RIPTiDe alone, adding subject-level drift adjustment further improved phenotype *r*BWAS rank stability from ρ=.838 to ρ=.886 and reduced SES *r*BWAS inflation from 54.5% to 35.3%. At the same time, relative to subject-level drift adjustment alone, the combined correction restored the spatial benefits of RIPTiDe: SES sensorimotor enrichment among the strongest 5% of edges fell from 1.54-fold to 1.05-fold, while the reduction in mean unsigned connectome-wide FC change increased from 7.8% to 24.2% and the reduction in spatial redistribution increased from 2.0% to 19.5%. Thus, although subject-level drift adjustment alone produced the greatest temporal stabilization and RIPTiDe alone produced the strongest normalization of SES sensorimotor enrichment, their combination retained substantial benefits of both approaches while also producing the greatest correction of the underlying connectome (**Table 3**).

### Validation with external physiological recording

In the n=717 subset of our sample with physiological recording data available for all four resting-state acquisitions, we replicated and expanded prior findings^11,12^ of the robust relationship between within-scanning ΔsLFO measured from the fMRI BOLD signal and within-scanning changes in peripheral physiology tied to arousal. Of 28 measures of cardiac and respiratory physiology derived from pulse oximetry and respiratory-belt recordings, within-scanning ΔsLFO was significantly related (FDR-corrected) to the within-scanning change in 18 of them (**Table 4**). For instance, greater increases in sLFO during scanning were significantly associated with greater reductions in mean heart rate, consistent with reduced arousal^18,19^. One of the strongest measures of peripheral physiology tied to sLFO, respiratory volume variability, was also significantly correlated with education-indexed SES (r = -.082, p = 0.028). Specifically, lower education – earlier found to be associated with a greater rise in sLFO during scanning (**Fig. 1c**) – was associated with a greater rise in respiratory volume variability during scanning, which has previously been implicated with declining arousal^20,21^. Thus, phenotype variability is accompanied by variability in physiological drift during fMRI scanning as measured both by the BOLD-derived sLFO signal and by externally recorded peripheral physiology.

**Table 4.** Correlations between ΔsLFO and externally recorded measures of peripheral physiology. 18 of 28 examined cardiac and respiratory measures were significantly correlated (FDR-corrected) with ΔsLFO (n=717 with complete physiology data across four resting-state acquisitions).

| **Δ physiology measure** | **Pearson r with ΔsLFO** | **p** | **FDR q** |
|---|---|---|---|
| Breathing-rate variability (MAD) | +0.263 | 8.77×10<sup>−13</sup> | 2.45×10<sup>−11</sup> |
| Mean interbeat interval | +0.221 | 2.19×10<sup>−9</sup> | 3.07×10<sup>−8</sup> |
| Breathing-rate variability (SD) | +0.218 | 3.69×10<sup>−9</sup> | 3.44×10<sup>−8</sup> |
| RVT variability (MAD) | +0.212 | 9.99×10<sup>−9</sup> | 7.00×10<sup>−8</sup> |
| Median heart rate | −0.206 | 2.70×10<sup>−8</sup> | 1.51×10<sup>−7</sup> |
| pNN50 (short-term HRV) | +0.184 | 7.49×10<sup>−7</sup> | 3.50×10<sup>−6</sup> |
| Relative low-frequency HRV power | +0.173 | 3.01×10<sup>−6</sup> | 1.20×10<sup>−5</sup> |
| Mean heart rate | −0.171 | 4.18×10<sup>−6</sup> | 1.46×10<sup>−5</sup> |
| RVT variability (SD) | +0.152 | 4.25×10<sup>−5</sup> | 1.32×10<sup>−4</sup> |
| Mean breathing rate | +0.132 | 4.07×10<sup>−4</sup> | .00114 |
| Longer-term HRV (Poincaré SD2) | +0.119 | .00142 | .00363 |
| Overall HRV (SDNN) | +0.114 | .00225 | .00525 |
| Short-term HRV (RMSSD) | +0.108 | .00385 | .00771 |
| Short-term HRV (Poincaré SD1) | +0.108 | .00385 | .00771 |
| Maximum interbeat interval | +0.099 | .00770 | .0136 |
| Median respiratory volume per time (RVT) | −0.099 | .00777 | .0136 |
| Relative high-frequency HRV power | −0.090 | .0164 | .0271 |
| Mean respiratory volume per time (RVT) | −0.087 | .0201 | .0313 |

### Physiological state as the dominant axis of brain functional organization during scanning

Finally, we examined the *r*BWAS of these peripheral physiological measures and the relation between their dynamics and connectome reweighting during scanning. For a circumscribed, representative panel, we selected five measures spanning average and variability in cardiac and respiratory functioning: mean heart rate, pulse rate variability (RMSSD), mean respiratory rate, respiratory rate variability (SD), and respiratory volume-per-time variability (RVT MAD).

We found that physiological state *r*BWAS effect sizes and links between physiological state dynamics and connectome reweighting were substantially larger than those of any of the other 284 examined non-physiological phenotypes (**Table 5**). The 10 non-physiological phenotypes with the strongest static *r*BWAS in conventionally processed data had values ranging from .080–.161; the *r*BWAS for the strongest physiological phenotype, respiratory volume-per-time (RVT) variability, was .242. This was 50.6% larger than the strongest non-physiological *r*BWAS: sex. The predominance of state physiology in the *r*BWAS hierarchy remained after RIPTiDe denoising and ΔsLFO adjustment (RVT variability: *r*BWAS =.192, rank 1; respiratory-rate variability: .145, rank 2; sex: .122, rank 3). And while the 10 non-physiological phenotypes with the strongest links to connectome reweighting in conventionally processed data (**Table S1**) had values of mean |r| and max |r| ranging from .044-.055 and .157-.179, respectively, those values for the strongest physiological phenotype linked to connectome reweighting (respiratory rate variability) were .136 and .304.

**Table 5.** *r*BWAS hierarchy including scan-synchronous physiological phenotypes. Top 10 phenotypes associated with connectome organization in different denoising and statistical adjustment conditions. Physiological measures taken during and prior to scanning are highlighted.

| **A. Conventionally processed; unadjusted for age/sex** |  |  |  | **B. RIPTiDe denoised + ΔsLFO adjusted; unadjusted for age/sex** |  |  |  |
| **Rank** | **Phenotype** | **n** | ***r*BWAS** | **Rank** | **Phenotype** | **n** | ***r*BWAS** |
|---|---|---|---|---|---|---|---|
| 1 | Respiratory volume per time variability | 717 | 0.242 | 1 | Respiratory volume per time variability | 717 | 0.192 |
| 2 | Respiratory rate variability | 717 | 0.169 | 2 | Respiratory rate variability | 717 | 0.145 |
| 3 | Sex | 717 | 0.161 | 3 | Sex | 717 | 0.122 |
| 4 | Height | 716 | 0.114 | 4 | Height | 716 | 0.085 |
| 5 | Grip strength (unadjusted) | 716 | 0.103 | 5 | Mean heart rate | 717 | 0.080 |
| 6 | Grip strength (age-adjusted) | 716 | 0.101 | 6 | Grip strength (unadjusted) | 716 | 0.080 |
| 7 | Hematocrit (sample 1) | 659 | 0.099 | 7 | Grip strength (age-adjusted) | 716 | 0.080 |
| 8 | Diastolic blood pressure | 710 | 0.090 | 8 | Hematocrit (sample 1) | 659 | 0.077 |
| 9 | Hematocrit (sample 2) | 634 | 0.089 | 9 | Diastolic blood pressure | 710 | 0.073 |
| 10 | Mean heart rate | 717 | 0.088 | 10 | Hematocrit (sample 2) | 634 | 0.072 |
| **C. Conventionally processed; age/sex adjusted** |  |  |  | **D. RIPTiDe denoised + ΔsLFO adjusted, age/sex adjusted** |  |  |  |
| **Rank** | **Phenotype** | **n** | ***r*BWAS** | **Rank** | **Phenotype** | **n** | ***r*BWAS** |
| 1 | Respiratory volume per time variability | 717 | 0.216 | 1 | Respiratory volume per time variability | 717 | 0.171 |
| 2 | Respiratory rate variability | 717 | 0.171 | 2 | Respiratory rate variability | 717 | 0.145 |
| 3 | Diastolic blood pressure | 710 | 0.118 | 3 | Diastolic blood pressure | 710 | 0.090 |
| 4 | Systolic blood pressure | 710 | 0.098 | 4 | Mean heart rate | 717 | 0.071 |
| 5 | Mean heart rate | 717 | 0.074 | 5 | Systolic blood pressure | 710 | 0.070 |
| 6 | Delay discounting (1 year, \$200) | 714 | 0.067 | 6 | Gait speed composite | 717 | 0.060 |
| 7 | Pulse-rate variability | 717 | 0.064 | 7 | Average weekend cigars (7 days) | 704 | 0.060 |
| 8 | Hours of sleep/night (PSQI) | 717 | 0.063 | 8 | Sleep duration (PSQI C3) | 717 | 0.058 |
| 9 | Eyeglass correction | 713 | 0.063 | 9 | Total cigars (past 7 days) | 704 | 0.057 |
| 10 | Inattention (DSM; raw) | 714 | 0.062 | 10 | Average weekday cigars (past 7 days) | 704 | 0.056 |

## Discussion

The present findings underscore the prominent spatial embedding of physiological arousal state in the brain’s functional connectome^6,11,22^ and the fMRI scanning environment as a perturbation of this state that differs systematically across subjects^13^ and the brain^12^. Phenotype-linked physiological drift across scanning and its spatially heterogeneous BOLD signal effects produce dual sources of structured phenotype–connectome covariance susceptible to misinterpretation as stable features of intrinsic brain organization. Unmodeled, these processes meaningfully confound BWAS of phenotypes across diverse domains.

We show that these two sources of distortion are best addressed by two-stage physiological modeling. Initial voxel-level physiological denoising with RIPTiDe targets the spatially heterogeneous impact of physiological drift at the signal level. Secondary, subject-level adjustment for scalar physiological drift then targets residual phenotype-linked between-subject covariance, appreciably enhancing RIPTiDe’s stabilization of phenotype *r*_BWAS_ effect sizes across scanning. Importantly, subject-level physiological modeling alone failed to address the spatial distortion induced by physiological drift.

Physiological drift should not necessarily be conceptualized as solely noise for discarding. Recent work suggests that individual differences in arousal-related physiological responses to the fMRI scanning environment could constitute meaningful, complementary signal in their own right^23–25^. More fundamentally, a latent arousal response propensity could be encoded in the stable functional connectome itself, such that the amount of physiological drift an individual undergoes in response to scanning may be predictable from their intrinsic functional connectome. This quantity may have its own important links to SES and broader phenotypes.

Overall, an individual’s BOLD fMRI data may encode at least three partially separable components: 1) a stable, intrinsic neuronal connectome 2) a neuronal embedding of current arousal, and 3) a non-neuronal, physiological embedding of current arousal. The present findings demonstrate the ontological and inferential importance of disambiguating these components for BWAS.

The reorganization of the phenotype BWAS hierarchy across scanning illustrates the inferential consequences of this distinction at the level of BWAS effect size. The uncorrected phenotype hierarchy partly reflected systematic differences in how participants’ physiological states evolved during scanning rather than only stable differences in intrinsic functional brain organization. Phenotypes associated with widening interindividual dispersion of arousal across scanning appeared disproportionately strong, whereas those associated with convergence of arousal levels across subjects appeared comparatively weak. Consistent with this account, nearly equal numbers of BWAS effects strengthened and weakened later in scanning, arguing against a nonspecific decline in data quality and instead implicating structured, phenotype-specific state reweighting. Accordingly, physiological correction changed not only the magnitude of individual BWAS effects but their relative ranking across phenotypes. These findings demonstrate that phenotype-linked differences in physiological trajectories during scanning can influence which phenotypes appear most strongly embedded in functional brain organization.

The concentrated arousal-related inflation of sensorimotor BOLD signal illustrates the corresponding consequence at the level of spatial topology. Physiological correction helps clarify why sensorimotor systems seem to consistently appear in phenotype brain maps associated with arousal (e.g., sleep, stimulant use) despite not being a recognized component of arousal regulation circuitry^26^. Namely, it appears to reflect a downstream broadcast of current arousal levels, rather than a neural imprint of person-specific arousal or habitual sleep quality.

Several limitations qualify these conclusions. Our sample is restricted to healthy young adults from a single cohort (HCP-YA), a narrower demographic range than the multi-cohort samples spanning childhood through adulthood in which the original SES-BWAS association was reported. We also operationalized SES using educational attainment, rather than neighborhood opportunity as was done in ABCD, as this metric was not measured in HCP-YA.

Taken together, these findings indicate that phenotype-linked physiological drift is a pervasive, substantial, and previously under-modeled contributor to BWAS effect size, stability, and spatial topology. Findings advance the reconceptualization of the fMRI scanner as a passive measurement environment to one that perturbs the biological substrate of measurement^3,27,28^. Given that the effects of this perturbation vary systematically across both subjects and the brain, modeling its effects is critical to disambiguating stable neural effects of interest.

## Methods

### Subjects

We performed secondary analysis of resting-state fMRI and behavioral data from the Human Connectome Project–Young Adult (HCP-YA) dataset, 1200 subject release. Subjects consented to participate under the approval of the Washington University in St. Louis Institutional Review Board. A detailed description of the recruitment for HCP-YA is provided by others^29–31^. Briefly, individuals were excluded by HCP-YA if they reported a history of major psychiatric disorder, neurological disorder, or medical disorder known to influence brain function. The primary analytic sample comprised 933 participants (503 female, 430 male) with complete data for all four resting-state fMRI acquisitions. Participants were an average of 28.67 years of age (SD=3.71, range=22–37). Educational attainment was available for 932 participants, who reported completing an average of 14.96 years of education (SD=1.77, range=11 or less to 17 or more). 701 participants self-identified as White, 131 as Black or African American, 58 as Asian, Native Hawaiian, or other Pacific Islander, 24 as multiracial, 2 as American Indian or Alaska Native, and 17 as unknown or not reported.

144 participants met DSM-IV criteria for Alcohol Abuse at some point during their lifetime and 54 met DSM-IV criteria for Alcohol Dependence; 148 participants reported more than 100 lifetime uses of marijuana; 244 reported a history of regular smoking, and 159 were current smokers. In the past 7 days, 153 participants reported drinking alcohol on four or more days; 111 participants reported smoking on all seven days. On at least one day of scanning, 103 participants tested positive for THC.

### fMRI Data Acquisition

HCP-YA neuroimaging data were acquired with a standard 32-channel head coil on a Siemens 3T Skyra modified to achieve a maximum gradient strength of 100 mT/m^29–31^. Gradient-echo EPI images were acquired with the following parameters: TR = 720 ms, TE = 33.1 ms, flip angle = 52°, FOV = 208 × 180 mm, Matrix = 104 × 90, Echo spacing = 0.58 ms, BW = 2,290 Hz/Px. Slice thickness was set to 2.0 mm, 72 slices, 2.0 mm isotropic voxels, with a multiband acceleration factor of 8. Resting-state data were acquired across two sessions on different days (REST1, REST2), each with two phase-encoding directions (LR and RL), yielding four resting-state runs (∼14.4 minutes each). Participants were instructed to lie still with their eyes open and fixated on a bright crosshair on a dark background. On day 1, REST1 RL preceded REST1 LR; on day 2, REST2 LR preceded REST2 RL. We therefore defined REST1 RL and REST2 LR as first-position runs and REST1 LR and REST2 RL as second-position runs.

### fMRI Data Processing

We began analyses with the HCP-YA minimally preprocessed^32^ and FIX denoised^33^ CIFTI dense time series fMRI data (i.e., “conventional” denoising). Briefly, minimal preprocessing removes spatial distortions, realigns volumes to compensate for subject motion, registers the echo planar functional data to the structural data, reduces the bias field, normalizes the 4D image to a global mean, and masks the data with a final FreeSurfer-generated brain mask^32^. FIX denoising further removes effects of motion, certain effects of non-neuronal physiology, scanner artefacts and other nuisance sources.

A second set of analyses additionally applied RIPTiDe sLFO denoising using “rapidtide” (version 3.1.11), a performance optimized open source implementation of the RIPTiDe processing stream (https://github.com/bbfrederick/rapidtide), described in detail previously^34^. For each resting-state acquisition, the systemic low-frequency waveform and its spatially varying delays were estimated from the pre-FIX, minimally processed data and the resulting delayed regressors were applied to the corresponding ICA-FIX–denoised data. Because zero-centered CIFTI data do not form a conventional volumetric EPI mask, an explicit valid-grayordinate mask was generated from locations containing finite data and nonzero temporal variance. This mask was supplied to RIPTiDe as the brain, global-mean inclusion, and correlation mask. Processing used the low-frequency filter band and a lag search range of −7.5 to 15.0 s, with no spatial smoothing or despeckling.

A third set of analyses performed edge-wise residualization of the conventional, FIX-denoised FC connectomes by subject-level physiological drift, defined as the difference between mean second- and first-position brain-wide sLFO strength (i.e., ΔsLFO). Spatially resolved sLFO strength was indexed by the *lfofilterR2* output of rapidtide. For each FC edge, ΔsLFO was regressed from FC values across participants. A fourth set of analyses applied the same procedure to the RIPTiDe-denoised FC connectomes. For BWAS involving these adjusted connectomes, the phenotype was likewise residualized with respect to ΔsLFO before its correlation with each adjusted FC edge.

For the conventional and RIPTiDe-denoised conditions, cortical grayordinate data were parcellated using the same 333-parcel Gordon cortical atlas used in Marek et al.^16,35^ Pairwise Pearson correlations were calculated between parcel time series and Fisher *z* transformed, yielding 55,278 unique undirected cortical edges per run. The ΔsLFO-adjusted connectomes were subsequently generated from these FC matrices as described above. Sensorimotor parcels were defined as SMhand and SMmouth. An edge was classified as sensorimotor-involving when either endpoint belonged to either network; these edges comprised 25.76% of all cortical edges. Association network edges were defined as those with both endpoints in default mode, frontoparietal, dorsal attention, ventral attention, cingulo opercular, salience, medial parietal, or parieto-occipital networks. For a specified edge class, enrichment among the strongest 1% or 5% of absolute phenotype–FC associations was calculated as the fraction of selected edges belonging to that class divided by the class’s fraction among all 55,278 edges. An enrichment value of 1.0 therefore indicated representation expected from atlas composition.

For scan-position analyses, each participant’s Fisher-*z* FC matrices in a given condition were first averaged across the two first-position runs and separately across the two second-position runs. For each edge, ΔFC was defined as second-position FC minus first-position FC. Aggregate unsigned connectome reweighting was quantified as the mean absolute ΔFC across edges.

Spatial redistribution of FC weights was quantified using the affine-adjusted root-mean-square residual between first- and second-position edge vectors, thereby discounting differences attributable to an overall affine shift in FC magnitude. To quantify phenotype associations with the spatial pattern of connectome reweighting, each phenotype was correlated across participants with ΔFC at every edge. The mean absolute phenotype–ΔFC correlation across the 55,278 edges summarized the strength with which that phenotype tracked connectome reweighting. For four-run-average analyses, all four Fisher-*z* FC matrices for a given condition were averaged within participant before phenotype associations were estimated. Thus, participant-level FC averaging always preceded between-participant BWAS estimation.

### BWAS Analyses

We performed BWAS for 284 demographic, cognitive, clinical, affective, physical function, sleep, and substance use phenotypes best matching the domains analyzed in Marek et al^16^. This phenotype set excluded imaging derived phenotypes, administrative and acquisition-completion fields, and in-scanner task performance. Educational attainment served as the index for SES. For each phenotype, scan session position (i.e., first and second), and fMRI processing condition, Pearson correlations were calculated across participants between the phenotype and every FC edge. Global brain-wide association strength, denoted *r*_BWAS_, was defined as the mean absolute edgewise correlation across all 55,278 edges. The difference in *r*_BWAS_ between second and first position runs for each phenotype was defined as BWAS change, with positive values indicating BWAS inflation and negative values indicating BWAS suppression. BWAS spatial maps were visualized using Connectome Workbench.

### Mediation Analysis

Crystallized cognition, physical endurance, and current smoking were entered as parallel mediators of the SES–ΔsLFO association (complete-case n = 925). The parallel mediation analysis adjusted for age and sex. Continuous predictors were standardized. The total-effect model predicted ΔsLFO from education, age, and sex; separate mediator models predicted each mediator from education, age, and sex; and the outcome model predicted ΔsLFO from education, all three mediators, age, and sex. The total indirect effect was defined as the sum of the three mediator-specific indirect paths. Confidence intervals for indirect effects were obtained using family-cluster bootstrap resampling to preserve HCP family structure. Mediation was interpreted as statistical decomposition of covariance rather than evidence of causal transmission.

## Data Availability

The HCP-YA dataset is publicly available on an open access repository (https://db.humanconnectome.org/app/template/Login.vm), which can be accessed after signing a data use agreement.

