## Supplement for "Phenotype-linked physiological drift during brain scanning reorganizes the connectome and distorts brain-wide association studies"

| Overall rank | Phenotype | Domain | n | Mean $\|r\|$ | 99th %ile $\|r\|$ | Max $\|r\|$ |
|---:|---|---|---:|---:|---:|---:|
| **1** | **Educational attainment** | **Socioeconomic** | **932** | **0.055** | **0.128** | **0.179** |
| 2 | Daytime dysfunction (PSQI component 7) | Sleep | 933 | 0.053 | 0.116 | 0.163 |
| 3 | Difficulty staying awake during daytime activities | Sleep | 933 | 0.051 | 0.115 | 0.155 |
| 4 | Penn Progressive Matrices: total skipped items | Cognition | 929 | 0.048 | 0.116 | 0.164 |
| 5 | Employment status | Socioeconomic | 932 | 0.047 | 0.113 | 0.170 |
| 6 | Beer/wine cooler consumption, past 7 days (total) | Alcohol use | 915 | 0.046 | 0.124 | 0.177 |
| 7 | Height | Anthropometry | 932 | 0.045 | 0.137 | 0.179 |
| 8 | Maximum drinks in 24 hours, past 12 months | Alcohol use | 886 | 0.044 | 0.124 | 0.183 |
| 9 | Crystallized cognition composite (age-adjusted) | Cognition | 928 | 0.044 | 0.115 | 0.181 |
| 10 | Penn Word Memory Test: median reaction time for correct responses | Cognition | 930 | 0.044 | 0.109 | 0.157 |

**Table S1**. ***Top phenotypes tracking spatial connectome reweighting across scanning sessions.*** The 10 phenotypes most associated with the spatial pattern of edgewise FC changes between the first and second runs of scanning sessions. Phenotypes are ranked by mean absolute edgewise phenotype-ΔFC correlation across all 55,278 connectome edges in the conventionally processed data. SES (educational attainment) showed the strongest association across all 284 phenotypes.

| Phenotype ranked by<br>Conventional | Rank<br>Conventional<br>(→ Corrected) | Phenotype ranked by<br>RIPTiDe + ΔsLFO | Rank<br>Conventional<br>→ Corrected |
| --- | --- | --- | --- |
| Sex | **1 (→ 1)** | Sex | **1 (→ 1)** |
| Grip strength (unadj.) | **2 (→ 2)** | Grip strength (unadj.) | **2 (→ 2)** |
| Grip strength (age-adj.) | **3 (→ 3)** | Grip strength (age-adj.) | **3 (→ 3)** |
| Height | **4 (→ 4)** | Height | **4 (→ 4)** |
| Hematocrit (sample 1) | **5 (→ 9)** | Anger/aggression | **7 (→ 5)** |
| Age | **6 (→ 6)** | Age | **6 (→ 6)** |
| Anger/aggression | **7 (→ 5)** | Fluid intelligence response time (PMAT) | **10 (→ 7)** |
| Drinks/day, past 12 mo. (SSAGA) | **8 (→ 12)** | Rule-breaking behavior (ASR) | **12 (→ 8)** |
| Hematocrit (sample 2) | **9 (→ 23)** | Hematocrit (sample 1) | **5 (→ 9)** |
| Fluid intelligence response time (PMAT) | **10 (→ 7)** | Externalizing problems, T-score (ASR) | **22 (→ 10)** |
| Max drinks/day, past 12 mo. (SSAGA) | **11 (→ 19)** | Critical items/problems (ASR) | **15 (→ 11)** |
| Rule-breaking behavior (ASR) | **12 (→ 8)** | Drinks/day, past 12 mo. (SSAGA) | **8 (→ 12)** |
| Sleep duration (PSQI C3) | **13 (→ 17)** | Antisocial problems, raw (ASR DSM) | **23 (→ 13)** |
| Agreeableness (NEO-FFI) | **14 (→ 16)** | Externalizing problems, raw (ASR) | **26 (→ 14)** |
| Critical items/problems (ASR) | **15 (→ 11)** | Perceived hostility | **20 (→ 15)** |
| Diastolic blood pressure | **16 (→ 39)** | Agreeableness (NEO-FFI) | **14 (→ 16)** |
| Hours of sleep/night (PSQI) | **17 (→ 30)** | Sleep duration (PSQI C3) | **13 (→ 17)** |
| Delay discounting: $200 at 1 yr | **18 (→ 24)** | Difficulty staying awake (PSQI) | **24 (→ 18)** |
| Heaviest-period max drinks/day (SSAGA) | **19 (→ 29)** | Max drinks/day, past 12 mo. (SSAGA) | **11 (→ 19)** |
| Perceived hostility | **20 (→ 15)** | Weight | **29 (→ 20)** |

**Table S2**. ***Top phenotype-connectome associations before and after physiological correction (without age and sex adjustment).*** The 20 highest-ranked phenotypes associated with four-run-average FC connectomes without age and sex adjustment, under conventional processing and under combined RIPTiDe + ΔsLFO physiological correction. Rank 1 denotes the strongest mean $r_{BWAS}$. Parenthetical values indicate each phenotype’s conventional-to-corrected rank change. Green indicates promotion to a stronger rank, red indicates demotion, and gray indicates no change.
